# Surround volume searches for binding partner detection in cryo-EM reconstructions

**DOI:** 10.64898/2026.12.11.773459

**Authors:** J. Peter Rickgauer, David Salcedo-Tacuma, David M. Smith, Kayvon Pedram

**Affiliations:** Department of Cell and Developmental Biology, School of Biological Sciences, University of California San Diego, La Jolla, CA 92093, USA; Department of Biochemistry and Molecular Medicine, West Virginia University School of Medicine, Morgantown, WV 26506, USA

## Abstract

*In situ* cryo-EM reconstructions capture not only the structure of a target complex but also its native binding partners. Here, we present surround volume (SV) search, which enables systematic detection of these binding partners, without the need for visible densities, via cross-correlation with high-resolution candidate models. In both ribosome and proteasome reconstructions from human cells, SV search reports location and orientation for varied, low-MW targets, including AlphaFold3 predictions, with statistical confidence relative to enantiomer controls.

## Main text

Advances in cryogenic electron microscopy (cryo-EM) now allow macromolecular complexes to be studied in cells (*in situ*), where they bind to their native interaction partners. In principle, 3D reconstructions *in situ* capture both the structure of a target complex and its native binding partners. Currently, detection of these binding partners requires a visible, unattributed density in a 3D reconstruction, which is then assigned manually or via comparison to candidate structures^1^. In effect, if a 3D reconstruction does not contain a visible density near the fitted target model, current methods offer few reliable routes to binding partner discovery. Here we describe an approach that we term surround volume (SV) search, which instead identifies, localizes, and orients specified binding partners with statistical confidence and without requiring the binding partner to be visible.

SV search, which can be considered a 3D extension of high-resolution template matching (HRTM^2,3^), involves rendering a candidate binding partner as a noise-free 3D model, then quantitatively comparing it by cross-correlation to all regions around the structure where it could bind, i.e. the “surround volume” (Figure 1A). In cases with no prior information about target location and orientation, the model is rotated incrementally through all possible orientations and the comparisons are repeated exhaustively throughout the volume. As a control, a search of the same size is performed for the candidate’s enantiomer, whose structure is biophysically implausible. We present the output of these searches as two plots, both reporting a signal-to-noise ratio (SNR), which is derived from cross-correlations with multiple comparisons correction (see *Methods*). The first plot shows SNR voxel by voxel in the surround volume (for clarity we present 2D cross-sections) and the second is an SNR survival histogram. The highest SNR value in a given search is considered only if it exceeds the highest value in its enantiomer search. If yes, a *p*-value for that SNR value is calculated via comparison to a Gaussian noise model (see *Methods*). Hits with SNR above enantiomer control and significant *p*-values give the binding site (location) and orientation of the candidate binding partner.

**Figure 1.**
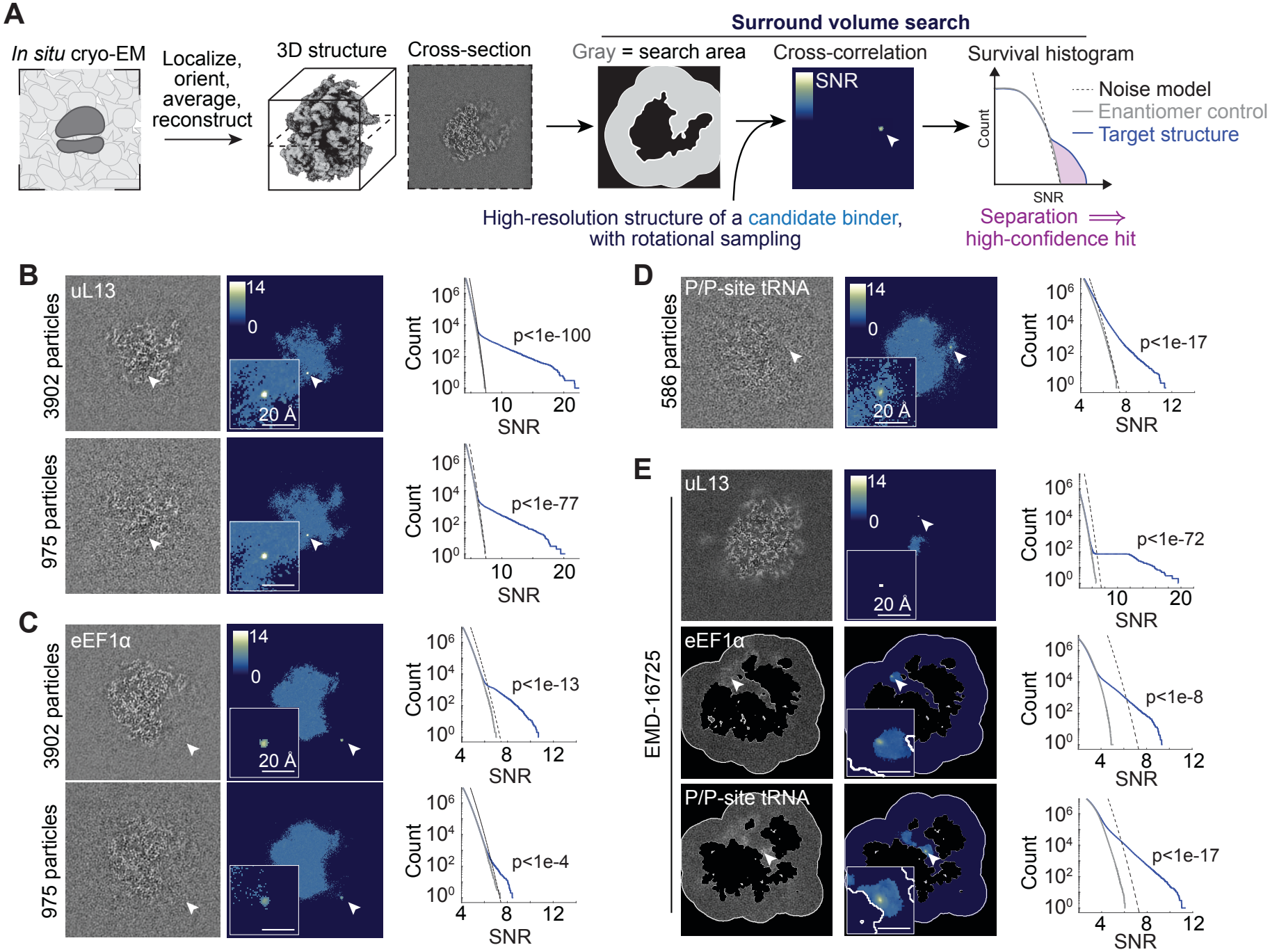
Schematic and demonstration: detecting invisible binding partners of macromolecules from sparse *in situ* reconstructions. **(A)** Cryo-EM datasets *in situ* are aligned to generate 3D reconstructions of a target macromolecule. The surround volume is searched by cross-correlation against an existing model by template matching. Matches with a statistically significant SNR exceeding a control (enantiomer) provide the location and orientation of the matching template. **(B)** Detection of uL13, a visible binding partner of 28S rRNA reconstructed in 3D from 3,902 particles (upper panels) and 975 particles (lower panels). **(C)** Detection of eEF1α, a non-visible binding partner of 28S rRNA in the same 3D reconstructions as (B). **(D)** Detection of P/P-site tRNA, a non-visible binding partner of 28S rRNA in the same 3D reconstructions as (B) and (C). **(E)** Detection of uL13, eEF1α, and P/P-site tRNA in half-maps of a published 3D reconstruction where visibility of the targets is limited. SNR scaling is consistent across all pseudocolored panels. Arrowheads indicate the highest SNR peak.

To benchmark this approach, we began by searching for anticipated binding partners of the large ribosomal subunit (LSU) derived from 2D HRTM image searches *in situ* for a ∼700 kDa fragment of 28S ribosomal RNA. In all cases, the candidate binding partners were chosen to be outside of the ∼700 kDa fragment used to generate the reconstruction^4^. Our first target uL13 (PDB: 6EK0) is a ∼23 kDa component of the ribosome LSU, which has been previously observed in *in situ* ribosome reconstructions^5^. A high-resolution structural model of uL13 was calculated at 1.07 Å/pix, rotated through 294,912 orientations using ∼3.75-degree increments, and cross-correlated against a reconstruction derived from all ∼3,900 particles or a randomly chosen subset of 975 (25%) (Figure 1B). The resulting detection matched uL13’s known location and orientation, illustrating that, as expected, a visible binding partner can be identified, localized, and oriented. Next, we searched the same two reconstructions for eEF1α (PDB: 6ZMO), a well-established translation cofactor that binds near the A-site of a subset of ribosomes. Although eEF1α is not present as any discernible density in either the low- or high-particle count reconstruction, it was localized and oriented by surround volume search (p<1e-13 and p<1e-4 for high and low counts, respectively; Figure 1C). P/P-site tRNA (PDB: 5AJ0, chain Bv) could also be detected without visibility in reconstructions from as few as 586 particles (15%) (Figure 1D). As anticipated^2^, the majority of the SNR for these targets came from high-resolution features finer than 20 Å (Supplementary Figure 1A). Notably, in all cases above, searched reconstructions were not subclassified by any feature (e.g., conformational state or cellular localization).

In order to assess whether SV searches can generalize to previously published 3D reconstructions, we repeated searches for uL13, eEF1α, and P/P-site tRNA using a published reconstruction determined by cryo-electron tomography (cryo-ET) and sub-tomogram averaging (EMD-16725^5^). Detection of uL13 was successful in a search of the full reconstruction volume, but for the remaining two targets, it was necessary to apply a suppression mask on the reconstructed ribosome itself and a collection mask that limited considered cross-correlations to a subregion of the surround volume (Figure 1E and Supplementary Figure 1B). Masking was employed in most subsequent SV searches; it improves sensitivity because (i) internal features of the reconstructed particle can compete for SNR with lower prevalence binders in the surround volume, and (ii) reducing the number of cross-correlations considered increases statistical power. Existing binding partner search algorithms (Powerfit^6,7^ and em_placement^8^) using the same ∼3,900 particle reconstruction were able to localize and orient uL13 (the visible positive control), but both failed to localize or orient eEF1α (Supplementary Tables 1-2).

To quantify SV search sensitivity, we characterized the SNR of five targets between ∼11-33 kDa (uL22, uL13, uL31, uL6, and eL22), which were excluded from the 28S template but expected to be bound at high prevalence (Supplementary Figure 2A-B). Varying the MW of each search template by truncating the contiguous length beginning at the C-terminus revealed that SNR scaled with the square root of the MW, similar to what was observed in 2D HRTM^2^ (Supplementary Figure 2C). SNR varied roughly linearly with the number of particles included in a reconstruction over the range tested (Supplementary Figure 2D). SNR also varied linearly with partial occupancy at a binding site, as estimated by replacing the orientations of subsets of 2D particle patches with randomly generated orientations prior to reconstruction (Supplementary Figure 2E). SNR is expected to decrease with increasing mismatch between the template used for the search and the true structure present in the reconstruction. To quantify this relationship, mismatches were introduced to high resolution search templates via controlled annealing in Phenix^9^ (Figure 2A). SNR varied linearly with root mean square deviation (RMSD) error in atom positions in the regime where SNR was above the noise floor of a search (Figure 2B-C and Supplementary Figure 2F). These data suggest that surround volume searches are sensitive to variations in template structure down to an RMSD error of ∼1 Å.

**Figure 2.**
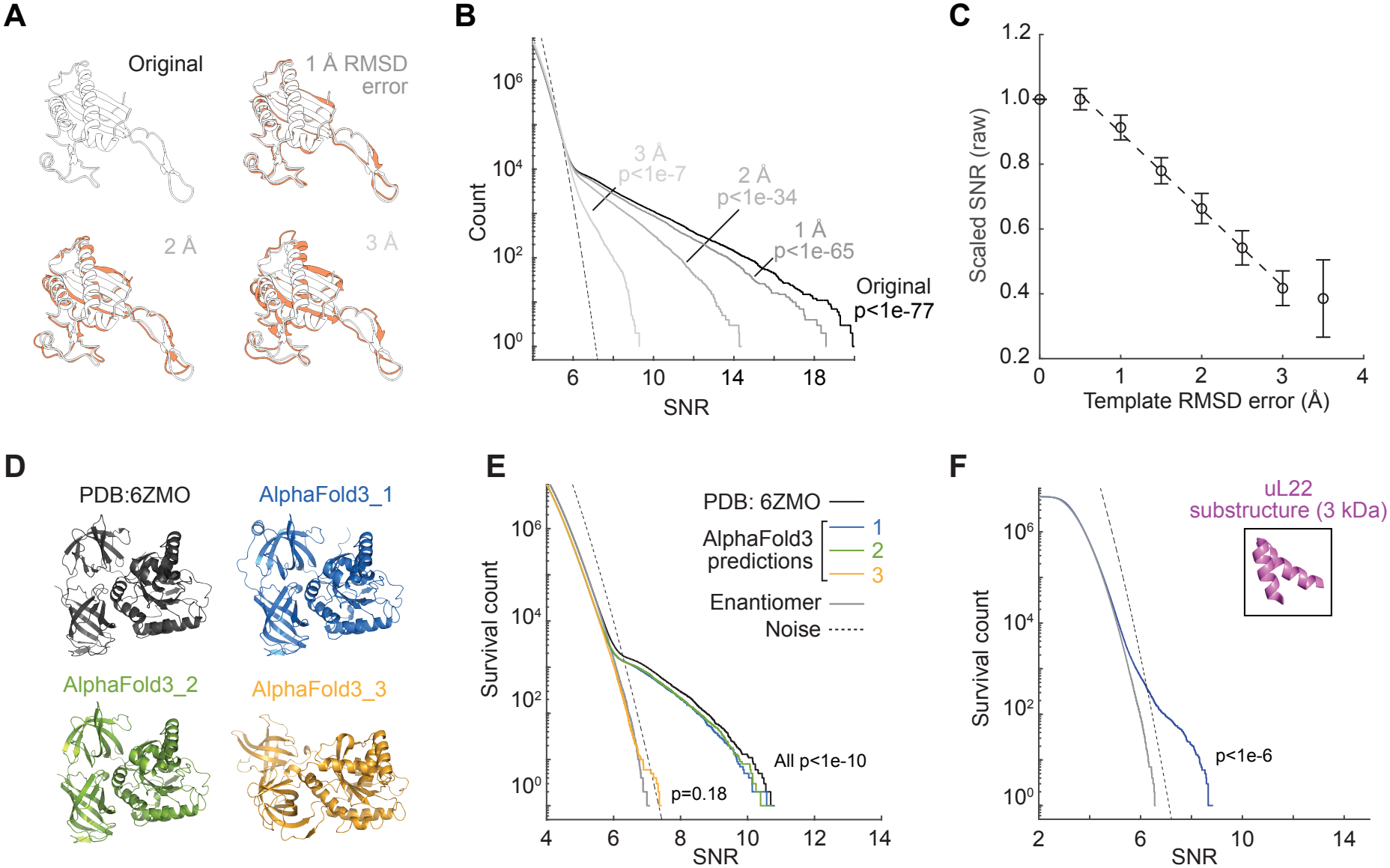
Detection sensitivity/limits and application to AlphaFold3-predicted structures. **(A)** Starting structure (white) and perturbed structures (orange) of uL22 (6EK0:chain LP). RMSD errors quantifying differences in the atomic structures are indicated. **(B)** Survival histograms from searches to detect mismatching structures at 0, 1, 2, and 3 Å RMSD error (traces go from dark to light). **(C)** Raw SNR seen in searches for templates at the indicated RMSD errors (mean and S.D. shown). See also Supplementary Figure 2F. **(D)** Starting eEF1α structure (PDB:6ZMO) and three candidate structures generated by AlphaFold3 using only the primary amino acid sequence. **(E)** Survival histograms for the starting (black) and AlphaFold3 structures (blue, green, gold). **(F)** Survival histogram for a 3 kDa target binding partner embedded in the 28S rRNA fragment surround volume detected from a 3,902 particle reconstruction using a full search.

An implication of these characterizations is that in cases where high-resolution structures for binding partners are not available, AlphaFold3^10^ models can be used, provided that the RMSD error in the predicted vs. actual structure is low. Figure 2D shows the eEF1α known structure (PDB: 6ZMO) alongside three different AlphaFold3 predictions based on amino acid sequence only. Surround volume search SNR sharply distinguished between AlphaFold3-predicted structures that matched or did not match an expected target structure (Figure 2E). Next, we searched the ∼3,900-particle reconstruction for a ∼3 kDa fragment of ribosomal protein uL22, a likely high-occupancy yet low-MW target that was initially excluded from the LSU search and could thus serve to test the limits of binding partner detection. This yielded a high-confidence match that agreed with its expected position and orientation in a fully assembled ribosome (Figure 2F).

To test whether surround volume searches can be applied to reconstructions other than the ribosome, we generated a 3D reconstruction of the mammalian proteasome derived from 2D HRTM image searches *in situ* for a ∼700 kDa template of the 20S component (7,599 particles; Figure 3A). Cellular cryo-ET has primarily characterized the 19S capped 26S proteasome^11–13^. In our case, we excluded the 19S cap from our search template, in order to make it possible to search for 19S components in our reconstruction without introducing bias^4^. The components of the 19S cap that interact directly with the 20S proteasome are six regulatory hexamerically-arranged ATPases (Rpt1, Rpt2, Rpt6, Rpt3, Rpt4, and Rpt5, numbered sequentially in ring order^14^) (Figure 3B). We began by searching for the full ∼40 kDa structure of each of these six ATPases, using a previously solved *in vitro* 26S proteasome structure (PDB:6MSB; chains A-F). This led to good matches for five of the six models, but the sixth gave the highest peak at an incorrect location (Figure 3C-D). These ATPases are composed of multiple flexibly linked subdomains that can undergo large conformational shifts.

**Figure 3.**
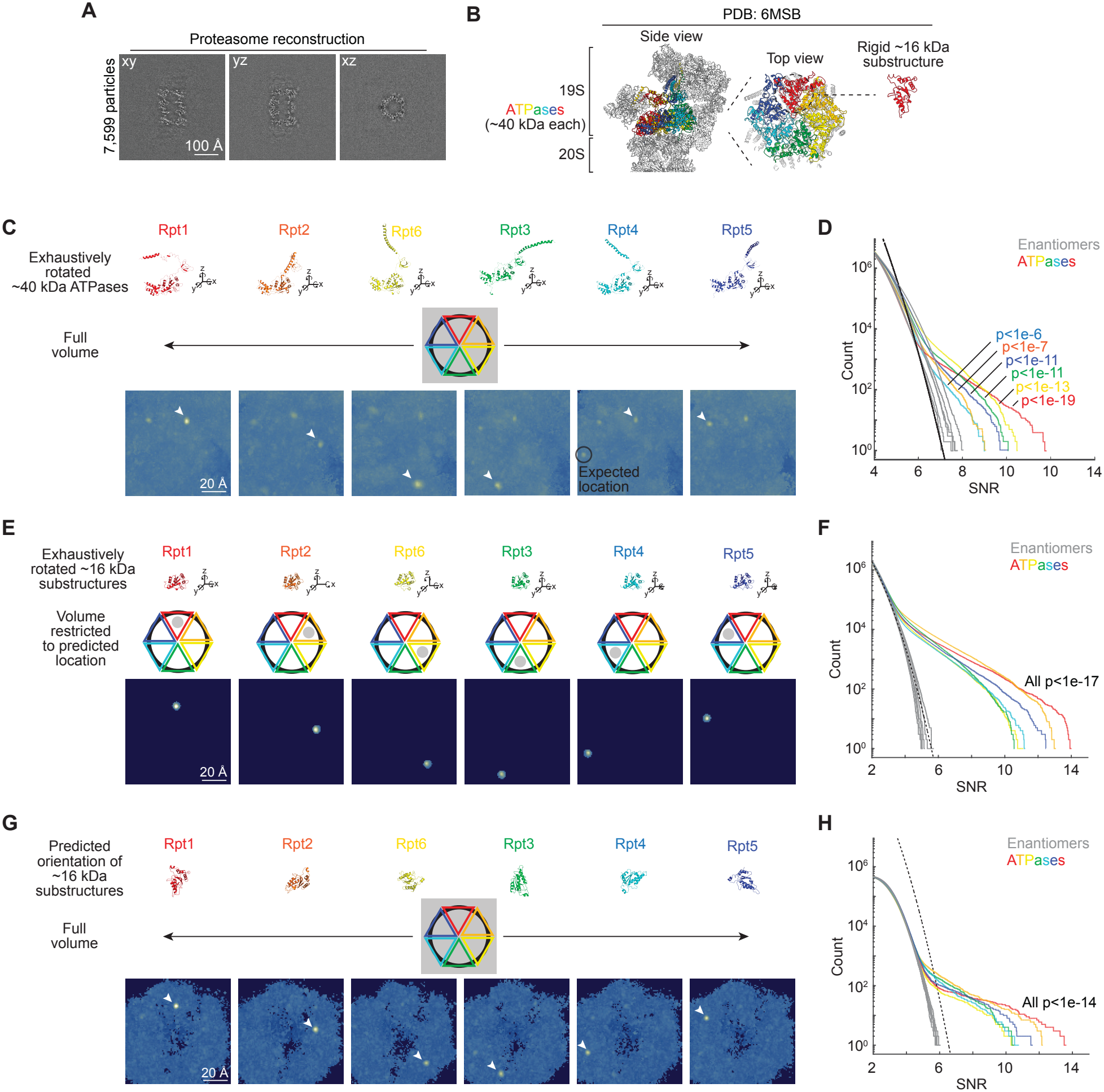
20S proteasome binding partners *in situ* with full and constrained searches. **(A)** Central sections of a proteasome reconstructed from 7,599 *in situ* 20S targets (15,198 projection views given C2 symmetry). **(B)** Side and top views of the 26S proteasome model with its 20S, 19S, and 19S ATPase components indicated. (**C-D**) Unconstrained search for full ATPase components of the hexameric complex. **(E-F)** Location-constrained searches to detect target fragments (∼16 kDa; *Methods*) of the hexameric ATPase complex in the 7,599-particle reconstruction. **(G-H)** Orientation-constrained searches to detect target fragments (∼16 kDa; *Methods*) of the hexameric ATPase complex in the 7,599-particle reconstruction. Arrowheads indicate highest SNR peak.

We wondered whether 3D high-resolution searches, by analogy to their 2D counterparts^2,3^, would benefit by separating flexibly linked domains into smaller, rigid targets. We chose a ∼16 kDa subregion of the AAA+ large subunit as a well-structured subdomain of each ATPase. These subdomains were highly similar structurally, with a maximum RMSD error of ∼0.92 Å, meaning SV searches would likely struggle to differentiate them (see Figure 2C). This system afforded us the opportunity to explore whether constraints based on prior knowledge from *in vitro* models could be used to improve SV sensitivity. We used an existing *in vitro* model of the 26S proteasome to constrain searches by location, orientation, or both. This involved docking of the *in vitro* model to our 20S reconstruction in ChimeraX^15^, and extracting the center of mass coordinates and relative orientation of each ∼16 kDa substructure (*Methods*). In one case, an exhaustive search of all orientations was performed while constraining the search volume to a sphere of ∼0.35 nm radius at each predicted ATPase location (Figure 3E-F). In another case, the predicted orientation of each ATPase was searched in the full surround volume of the 20S proteasome (Figure 3G-H). Finally, both location and orientation constraints were applied (Supplmentary Figure 3A-B). Location and orientation constraints, applied alone and in combination, allowed binding of each of the six ATPase subdomains to be differentiated, despite their low RMSD error differences.

In summary, we present a computational method for binding partner detection in *in situ* cryo-EM reconstructions which does not require visible densities. We expect SV searches will find most use in cases where large datasets are not attainable, due to a complex being difficult to detect with confidence, sparsely distributed in the sample, or, most importantly, divided into unmanageably small subsets by conformation, cell, subregion, or treatment. A core limitation of SV searches is the requirement for a high-resolution template of a candidate binding partner which closely matches its true structure in the data. Given the ability of SV searches to detect even single-digit kDa binders *in situ*, template truncation, especially to high confidence, rigid, or abundant substructures, can aid sensitivity. Use of structural prediction algorithms such as AlphaFold3 may enable high throughput searching of many candidate models and model conformations for presence *in situ*. Such efforts may also present a path forward to refining sequence-based structure prediction tools hitherto trained only using *in vitro* datasets.

## Materials and Methods

### Cell culture and sample preparation for cryo-electron microscopy

Human U2OS cells (ATCC, lot #64048673, P6) cultured in Dulbecco’s modified eagle medium (DMEM; Corning 1X 17-205-CV; lot #10425007) supplemented with 10% FBS (Gibco, lot #K23233) and 2 mM/1% L-glut were plated and incubated at 37 °C/5% CO_2_, and passaged up to P10 approaching confluency before resuspension and seeding at a concentration of ∼24,000 cells/mL on UltrAuFoil R1.2/1.3 300 mesh grids. Just before cell-seeding, grids were glow-discharged on a Ted Pella Easiglow plasma cleaner at -15 mA for 60 s, and then transferred under sterile conditions to a biosafety hood. Glow-discharged grids were next coated by floating them individually foil-side down for 10 min on a 25 μL drop of poly-L-lysine (Poly-L-Lysine 0.01%; Sigma-Aldrich #P4707) placed on Parafilm. Each grid was then briefly rinsed by immersion into a reservoir of DPBS before transferring to a custom-made Delrin carrier with 3 mm grid-support bore-outs, and then seeded dropwise at a final concentration of 24,000 cells/mL. After 72 h of incubation at 37 °C/5% CO_2_, cell-seeded grids were transported to an in-house humidity-controlled freezing facility using a mobile incubator maintaining the same conditions. Using a Leica EM GP2, grids with cultured cells were automatically backside blotted for 3 s at 95% relative humidity and 35° C and then plunge-frozen in liquid ethane in a cryogen cup maintained at -180 °C. Plunge-frozen grids were rapidly transferred into liquid nitrogen (LN) and stored under LN or LN vapor up through cryo-EM imaging.

### 2D image acquisition and pre-processing

Cryo-EM images were acquired using a Titan Krios microscope (Thermo Fisher Scientific) operating at 300 kV and equipped with a spherical aberration corrector, an energy filter (slit width=10 nm), and a Gatan K3 direct electron detector. Images were acquired as movies (0.05 sec/frame) in super-resolution mode at a physical pixel pitch of 0.857 Å over a total of either 60 or 120 frames. Only the first 60 frames of each movie (cumulative exposure ∼30 e-/Å^2) were analyzed by applying gain reference-correction, frame-to-frame alignment, exposure-weighted filtering, and twofold downsampling to the physical pixel size using a previously established *unblur*^16^*-*based pipeline^3^.

### 3D reconstruction from HRTM-detected particles

Particles were localized and oriented in 2D images using the *smappoi_search_global* program from *smap_v2.1* (https://github.com/jpr-smap/smap_v2.1) with a resampled pixel pitch of 1.5 Å during the search. Particle orientations, positions and defocus values were then taken directly from 2D HRTM searches with patches extracted at the original resolution from each micrograph after local optimization in 2D projection^2,3^. Each transformed and whitened patch was then multiplied by the contrast transfer function (CTF), which was computed assuming the particle’s astigmatic defocus at 300 kV as first estimated using CTFFind4^17^ and later refined using *smap_v2.1* with spherical aberration *C_s_* = 0.001 mm, no amplitude contrast, and envelopes accounting for temporal coherence (*C_c_* = 2.7 mm, energy spread 0.7 eV) and spatial coherence (illumination aperture=0.05 mrad). Each particle patch was cropped at the refined sub-pixel position, followed by mean-subtraction and whitening by its own noise spectrum *S*, taken as the square of the rotationally averaged Fourier amplitude of that patch.

For each particle, the weighted transform *F·CTF/S* and the weight matrix *CTF²/S* were inserted into two separate Fourier-space accumulators, *q₁* and *q₂*. Fourier-transformed patches were inserted through the central pixel of a volume at the particle’s orientation. Interpolation used a windowed sinc kernel (Hamming window, *a₀* = 0.53836, 5-voxel width) into a half-space volume (each image transform is Hermitian) for efficiency in storage and later recombination as subset reconstructions. Cumulatively summed volumes *q₁* and *q₂* were provided separately to the search step, allowing substitution of *q₂* with uniform values where a control was sought or where no original *q₂* was available (e.g., in Figure 1E). For the 20S proteasome, C2 symmetry was imposed by symmetry expansion, inserting each particle’s patch at both its determined orientation and at the orientation obtained by applying the C2 operator.

### Template generation

Template generation was performed as in Rickgauer *et al.* (2024)^3^. In brief, templates for candidate binding partners were calculated using the ATOM records of mmCIF models, excluding HETATM records. Where indicated, single chains were extracted in *smappoi_search_global* or ChimeraX (Supplementary Table 3). Atomic coordinates were centered on their mean position and then modeled as an electrostatic potential using a sum of five Gaussians with the electron scattering-factor parameterization as implemented in InSilicoTEM^18^. Each atom’s contribution was truncated at 15 Å from its center, all atomic B-factors were set to 0 Å², and each Gaussian was further broadened by 16*Δx*² (*Δx* = pixel size). Before concluding template generation, the summed potential was repositioned to center its own center of mass by phase shifts and then converted to a scattering potential, assuming phase shifts for 300 kV incident electrons. Mirrored templates were generated by reflecting every atom’s position through one plane before its potential was calculated.

### Surround volume search

Exhaustive searches compared a reconstruction to a template at each of 294,912 orientations at every voxel of the search box except where noted (Supplementary Table 3). Template orientations were sampled uniformly on *SO(3)* by Hopf fibration at a grid level of 4 (“R4”), resulting in a mean incremental spacing of about 3.75 degrees^19^.

#### Map preparation

The Fourier-transformed *q₁* was expanded back into a full Fourier volume by Hermitian symmetry, transformed back to real space, and then cropped to the desired search volume. Volume *q₂* was resampled to the same grid by linear interpolation. Where indicated, the real-space volume was multiplied before cross-correlation by a suppression mask that varied between zero and one with a cosine edge to exclude the core complex (see Supplementary Table 3 for lists of masks that were used here). Where a collection mask was used, correlation values were kept only at voxels inside it.

#### Cross-correlation

Just before a search, the scattering potential volume was padded or cropped to match the size of the search box and then divided voxelwise by sinc²(*r*/*N*), where *r* is the distance from the box center and *N* is the box size, to compensate in advance for trilinear interpolation of its Fourier transform during the rotation step. The template was then Fourier transformed and its DC value was set to zero. At each orientation *R*, the template transform *T* was rotated by trilinear interpolation, and the cross-correlation, *C*, was then calculated at each orientation and normalized by the template power weighted by the reconstruction weights, *Σ q₂|T_R|²*. Running sums of *C* and *C²* were accumulated at every voxel over all orientations in order to allow flat-fielding (see below). Only the highest values in each per-orientation *C* were stored for later analysis (typically, 100 values; Supplementary Table 3) along with their voxel coordinates and orientation index. For searches of EMD-16725^5^, one half-map was Fourier transformed to give *q₁*, and *q₂* was generated with values set to 1 across the volume.

#### Flat-fielding, mirror-image control, and significance testing

Each stored correlation value was converted to an SNR by subtracting the mean and dividing by the standard deviation of *C* at that voxel across all 294,912 orientations^2^. The original and mirror-image templates were flat-fielded separately, each with its own per-voxel statistics. Enantiomer searches used a mirror-image template with the same composition and size but reversed handedness. A peak was reported only if its SNR exceeded the highest SNR found anywhere in the mirror-image search. Flat-fielded SNR values were taken to follow a standard normal distribution, representing the null hypothesis. The significance of the highest SNR in each search was assessed with a Bonferroni correction for the number of tests, capped at a value of 1, where

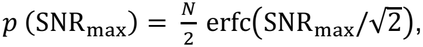

and *N* is the product of the number of orientations and the number of voxels tested, with the latter specified by a collection mask or otherwise counting all voxels in the reconstruction (Supplementary Table 3). For a full search of a 324^3^-voxel volume with no collection mask and 294,912 orientations, *N* ∼1.0 × 10¹³, an SNR of ∼7.74 corresponds to a *p*-value of 0.05.

### Characterization of factors influencing surround volume search sensitivity

#### SNR vs. number of particles, SNR vs. occupancy (reconstruction perturbations)

A binding partner’s detectability in a 3D reconstruction should depend on both the intrinsic SNR of the reconstruction as well as the fractional occupancy of the binding partner. To characterize these dependencies, we generated 3D reconstructions from subsets of localized and oriented experimental patches of 15%, 25%, 50%, and 75% of particles chosen pseudo-randomly from the full list, and then either (i) omitted the remaining particles from the 3D reconstruction (leading to lower-SNR reconstructions from coherent densities) or (ii) included the remaining particles but with newly assigned random orientations (leading to partial occupancy composed with native structural noise at binding sites). 3D reconstructions were then searched using 5 templates associated with the ribosome (but excluded from the 2D image-search template) using the same procedure.

#### SNR vs. molecular weight (MW) and RMSD template error (template perturbations)

A binding partner’s detectability in a 3D reconstruction should also depend on the number of atoms included in the template (MW) and its structural error from a true match^2^. To estimate MW dependence, the 3D reconstruction was first searched for each of 5 chains (Supplementary Figure 3A-B). After validating the location-orientation coordinates (LOC) of the highest peak, a new template was calculated that excluded a subset of atoms beginning at one end of the chain and then rotated and shifted to align with the full (all-atoms) template. The cross-correlation of the reduced template was then calculated and divided by the original (all atoms included) cross-correlation to yield SNR scaled from 0 to 1. To estimate the dependence of SNR on template error, we applied a similar template-substitution procedure but rather than using templates with reduced atom counts, we introduced substitute templates that deliberately included controlled structural differences relative to the original template. These templates were generated using the Simple Dynamics module in Phenix (Secondary Structure Restraints=yes; Cartesian Dynamics window; temperature and number of steps varied from 500-1750), selecting a subset within 0.05 Å of the desired RMSD error (as measured in Phenix) for further use. These erroneous templates were then used in full orientation searches of the original 3D reconstruction.

#### Spatial frequency dependence of matching templates

Spatial frequency dependence (Supplementary Figure 1) was calculated using a low-pass filter with a variable cutoff and a cosine edge in Fourier space (full width=0.01 Å^-1^). In each case the matching template identified from the search was rotated into the identified orientation and normalized to zero mean and S.D.=1. After cross-correlation against the normalized reconstruction, the SNR at the known peak voxel was then extracted and plotted.

#### AlphaFold3 model generation

AlphaFold3 models were generated using the AlphaFold server (https://alphafoldserver.com/) to predict the structure of human eEF1α, isoform 1, residues 5-444 (P68104) and compared to PDB:6ZMO (chain CD). Four of five models generated during one prediction run (ID: data_2c751f0900243b81) yielded hits in searches (two are shown in Figure 2E), while a fifth model (also shown in Figure 2E) did not.

### Comparison of surround volume searches to existing binding partner detection algorithms

Two existing techniques were tested for their ability to localize and orient uL13 (visible) and eEF1α in the ∼3902 particle ribosome reconstruction. Both succeeded in detection of uL13 (Supplementary Tables 1-2). An exhaustive 6D search using rigid-body fitting with PowerFit^6,7^ on the unmasked 3,902-particle reconstruction from the 700 kDa 28S ribosome rRNA template (3.5 Å, 3.8° sampling) scored eEF1α (PDB: 6ZMO, chain CD) and its enantiomer indistinguishably (z/σ = 3.37 vs. 3.34) and produced no reliable solution (rank 1/2 separation 0.10σ; reliability threshold ∼2.5σ; Supplementary Table 1). Likelihood-based docking with em_placement^8,20^ into half-maps from the same reconstruction also found no significant solution for either hand (top log-likelihood gain, LLG = 27.1 for eEF1α vs. 15.5 for its enantiomer; significance threshold ∼60), and the top two eEF1α solutions were roughly equal (LLG 21.04 vs. 20.96; Supplementary Table 2). Although both hands were placed approximately at the A-site, neither placement was significant and the two differently handed models were not distinguished.

### Substructure templates and constrained proteasome searches

Templates and masks for constrained searches were prepared using ChimeraX v1.12. The *in vitro* model (PDB: 6MSB) was opened with the reconstruction and docked into it by rigid-body fitting (fitmap). For each ATPase, the substructure (chain and residue range) was selected and saved as a separate mmCIF file in the coordinate frame of the reconstruction, so that the template retained the orientation predicted by the docked model. The center of the substructure was calculated from its atomic coordinates (measure center). A location mask on the grid of the reconstruction was made in three steps using ChimeraX commands: (i) the reconstruction was duplicated and every voxel set to one (volume threshold); (ii) all voxels outside a sphere of radius *r* (in Å) centered on the substructure were set to zero (volume erase); (iii) the result was saved in MRC format as a binary single-precision volume. Starting from a copy of the reconstruction ensured that box size, voxel size and origin matched exactly, and erasing from a uniform volume avoids residual fragments (“dust”) that can remain when a density map is erased. In searches constrained by location, this mask served as the collection mask, and the *p*-value was determined using the number of voxels in this mask.

## Code availability

Code will be available to reviewers on GitHub and will be made publicly available following peer review and publication.

## Data availability

Data supporting the findings of this study are available within the article and its Supplementary Information. Cryo-EM datasets and reconstructions generated in this work will be available to reviewers on EMPIAR and will be made publicly available following peer review and publication.

## Acknowledgements

We thank Winfried Denk (Max Planck) for foundational discussions and contributions. We thank Jennifer Lippincott-Schwartz (HHMI Janelia) for helpful discussions. We thank Zhiheng Yu, Shixin Yang, Rui Yan, and Xiaowei Zhao (HHMI Janelia) for access to and support for cryo-electron microscopy facilities. This work was supported by the National Institutes of Health grant R01NS146376 (D.M.S.). This work was supported by the Howard Hughes Medical Institute and the School of Biological Sciences at the University of California San Diego (K.P.).

## Author contributions

J.P.R. designed, performed, and analyzed experiments, unless noted otherwise. D.S.T contributed to proteasome data analysis. K.P. and D.M.S. provided conceptualization and supervision. J.P.R. and K.P. wrote the manuscript with input from all authors.

## Supplementary Figures and Supplementary Figure Captions

**Supplementary Figure 1.**
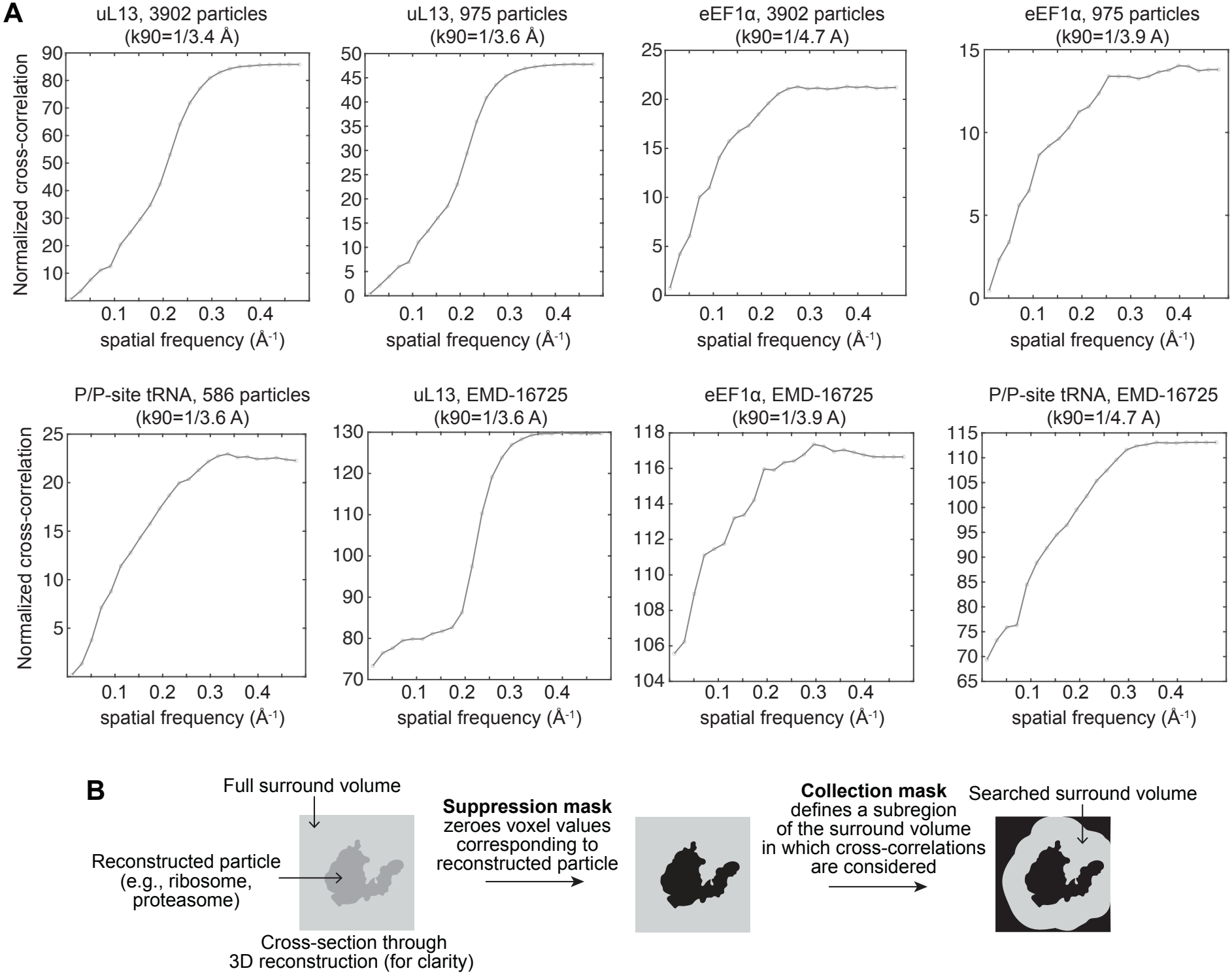
Spatial frequency dependence and influence of masking on SV searches, related to Figure 1. **(A)** Spatial frequency dependence of eight matching templates from Figure 1 (see *Methods: Spatial frequency dependence*). “k90” values indicate the low-pass spatial frequency cutoff at which 90% of the maximum SNR is reached. Note that unlike SNR, values reported here are not flat-fielded (*Methods*). **(B)** Cartoon schematizing concepts underlying suppression and collection masking.

**Supplementary Figure 2.**
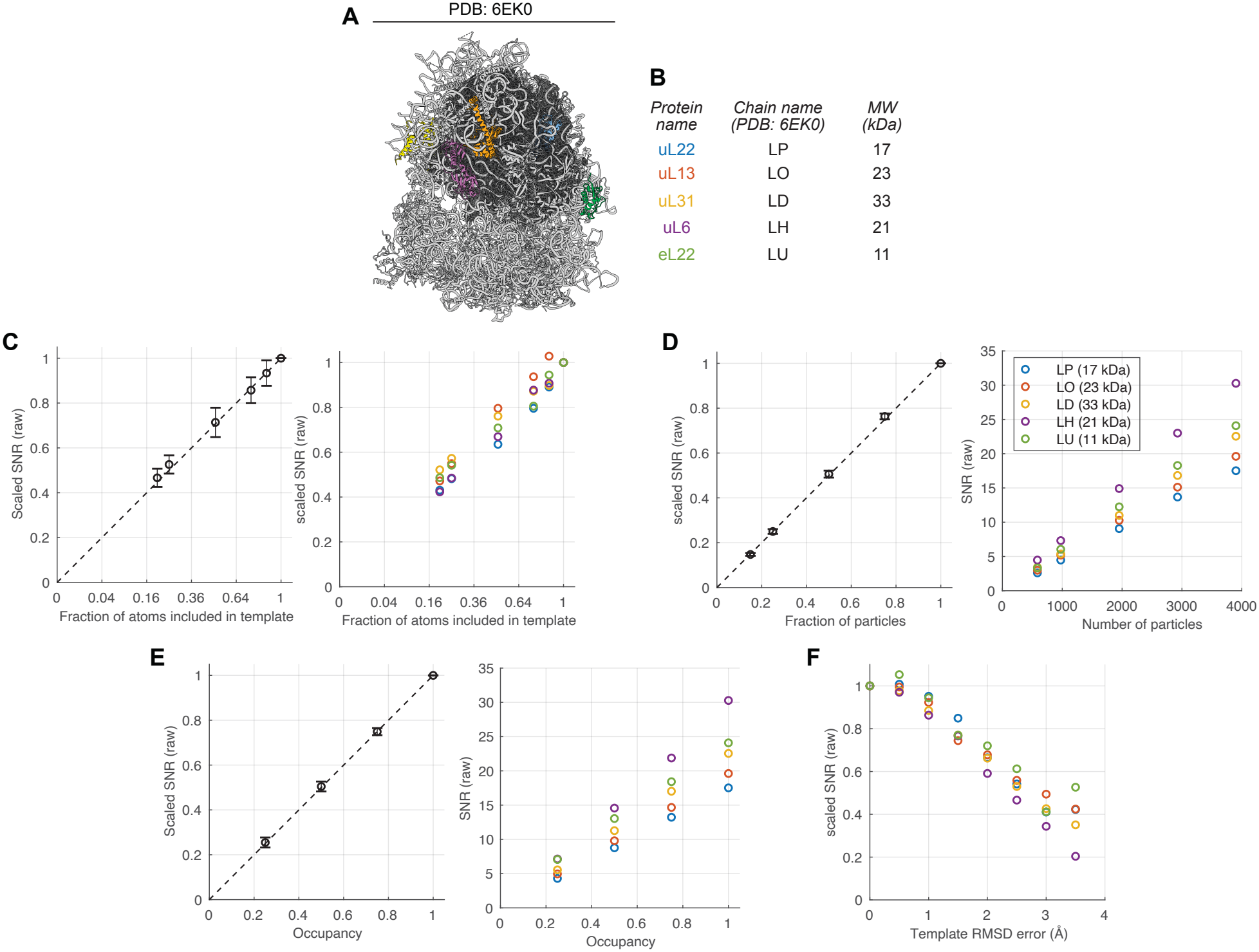
Characterization of SV search sensitivity to molecular weight, particle count, occupancy, and template RMSD error, related to Figure 2. **(A)** Ribbon diagram of the human ribosome structure (PDB: 6EK0). Dark gray spherical feature represents the ∼700 kDa 28S template used to detect ribosomes in 2D HRTM image searches prior to 3D reconstruction. Color-coded regions correspond to the ribosome large subunit proteins in panel (B), which are outside of the dark gray region. **(B)** Table of ribosome large subunit proteins depicted in panel (A) and used in characterization of SNR dependencies shown in panels (C-F). **(C)** Dependence of SNR on the fraction of atoms included in the template. Note non-linear x-axis. **(D)** Dependence of SNR on the number of particles included in a reconstruction, i.e. fraction of an aligned particle set. **(E)** Dependence of SNR on simulated occupancy of a binding target (*Methods*). **(F)** Dependence of SNR on template root mean squared displacement (RMSD) error. Mean +/- S.D. shown, calculated after dividing each target’s SNR by its own maximum.

**Supplementary Figure 3.**
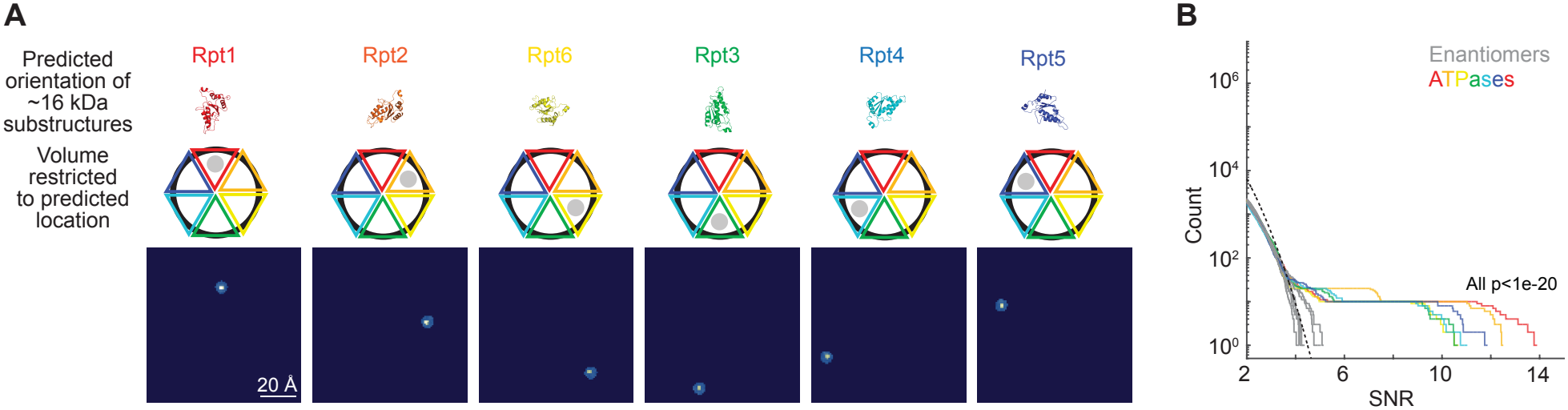
Combination of volume and orientation constraints for ATPase detection, related to Figure 3. (**A-B**) Location- and orientation-constrained searches to detect target fragments (∼16 kDa; *Methods*) of the hexameric ATPase complex in the 7,599-particle reconstruction. Arrowheads indicate highest SNR peak.

